# Novel Decorin-CreER^T2^ Mouse Lines for Lineage Tracing of Aortic Adventitial Fibroblasts

**DOI:** 10.64898/2026.12.18.774851

**Authors:** Sohei Ito, Liyuan Zhu, Hongyu Liu, Jessica J. Moorleghen, Jifeng Zhang, Y. Eugene Chen, Hong S. Lu, Alan Daugherty

## Abstract

Adventitial fibroblasts have been implicated in aortic biology and pathophysiology, but their fate and contributions to aortic aneurysm and dissection remain poorly understood, partly because existing fibroblast-targeting Cre driver lines also label subsets of smooth muscle cells (SMCs). Single-cell RNA sequencing analyses revealed abundant decorin (*Dcn*) mRNA in aortic fibroblasts but minimal abundance in SMCs. Accordingly, we generated two inducible *Dcn*-CreERT2 mouse lines using P2A- and internal ribosome entry site (IRES)-based strategies. Both lines were crossed with Rosa26-Ai14 reporter mice to characterize the distribution and cellular identity of *Dcn*-lineage cells. Following tamoxifen administration, *Dcn*-lineage cells were predominantly localized to the adventitia throughout the aorta in both sexes, with sparse labeling in the endothelial layer along the inner curvature of the ascending aorta. Both mouse lines exhibited comparable labeling patterns. Immunostaining demonstrated that the *Dcn*-lineage reporter identified a broader adventitial cell population than platelet-derived growth factor receptor α (PDGFRα) immunostaining, with substantial overlap between the two signals. Importantly, neither mouse line exhibited detectable colocalization of the lineage reporter with MYH11, an SMC marker. Collectively, these two *Dcn*-CreERT2 mouse lines provide valuable genetic tools for lineage tracing and conditional gene manipulation to elucidate the fate, functions, and pathological contributions of adventitial fibroblasts in aortic diseases.

## INTRODUCTION

Aortic aneurysm and dissection are life-threatening diseases associated with high mortality.^1^ Despite substantial advances in surgical management, effective pharmacological therapies that directly target the underlying mechanisms of aortic disease remain to be established. Therefore, identifying the cellular origins of cells that contribute to aortic pathology is essential for elucidating disease mechanisms. Although adventitial fibroblasts have been implicated in vascular remodeling, their fate and contribution to aortopathy remain poorly understood.

Lineage tracing of aortic fibroblasts remains challenging due to the limited availability of genetic tools that distinguish fibroblasts from SMCs. Several Cre driver lines, including *Tcf21*-CreER^T2^, *Col1a2*-CreER^T2^, and *Pdgfra*-CreER^T2^, have been used to label fibroblast populations in cardiovascular tissues. However, compelling evidence indicates that these Cre lines also label subsets of smooth muscle cells (SMCs).^2-4^ This overlap complicates the interpretation of fibroblast lineage-tracing studies in aortopathy and highlights the need for alternative lineage-tracing strategies that label fibroblasts without concomitant labeling of SMCs.

## METHODS

### Data availability

The data and study materials are available from the corresponding author upon reasonable request.

### Mice

Ai14 (B6.Cg-*Gt(ROSA)26Sor*^*tm14(CAG-tdTomato)Hze*^/J; Stock No. 0071914) mice were obtained from The Jackson Laboratory. Decorin (*Dcn*) CreER^T2^ mice were generated by replacing the *Dcn* stop codon in exon 8 with a P2A-CreER^T2^ cassette containing a ribosome-skipping 2A peptide or by inserting an internal ribosome entry site (IRES) followed by CreER^T2^ into the same region. Male *Dcn-CreER*^*T2*^ mice were bred with female Ai14 reporter mice. *Cre* genotypes were determined by polymerase chain reaction of tail-tip DNA.

Mice were housed in individually ventilated cages (up to 5 mice per cage) on a 14-hour light/10-hour dark cycle. Room temperature and relative humidity were maintained at 21 ± 2 °C and approximately 50%, respectively. After weaning, mice were provided with a standard rodent diet (Teklad Irradiated Global 18% Protein Rodent Diet, No. 2918, Inotiv) and water ad libitum. Both male and female mice were studied. All animal procedures were approved by the University of Kentucky Institutional Animal Care and Use Committee (protocol No. 2018-2967).

### Tamoxifen Administration and Genetic Fate Mapping

Tamoxifen (75 mg/kg) was administered intraperitoneally once daily for 5 consecutive days at approximately 4–5 weeks of age. Aortic tissues were collected 1 week after the last dose of tamoxifen injection.

### Tissue Collection and Sectioning

After perfusion with saline to remove blood from the heart and aorta, the entire aorta was fixed in 4% (wt/vol) paraformaldehyde overnight, and then incubated in 30% sucrose for another 24 hours. Tissues from four aortic regions, including ascending, descending thoracic, suprarenal abdominal, and infrarenal abdominal aortic regions, were embedded in optimal cutting temperature compound (OCT) and sectioned at 10 µm using a cryostat for tdTomato detection and immunofluorescent staining.

### Immunofluorescent Staining

Frozen sections (10 μm) were washed in phosphate-buffered saline and mounted in DAPI-containing antifade medium (ab104139, Abcam) for tdTomato detection. For immunofluorescent staining, aortic tissue sections were stained for DCN, PDGFRα, or MYH11. Images were acquired by tile scanning on a Nikon AX R confocal microscope.

## RESULTS AND DISCUSSION

Our single-cell RNA sequencing analyses (GSE275132)^5^ consistently demonstrated abundant decorin (*Dcn*) mRNA in fibroblasts (**Figure A**), with minimal abundance in SMCs. DCN is a small leucine-rich proteoglycan abundant in the extracellular matrix that regulates collagen fibrillogenesis and modulates signaling pathways.

Immunostaining revealed that DCN protein was localized predominantly to the aortic adventitia in mice (**Figure B**). Based on these findings, we hypothesized that *Dcn* could serve as a marker for fibroblast lineage tracing and therefore generated two *Dcn-*driven CreER^T2^ mouse lines. The first line was generated by replacing the Dcn stop codon in exon 8 with a P2A-CreER^T2^ cassette containing a ribosome-skipping 2A peptide. The second line was generated by inserting an internal ribosome entry site (IRES) followed by CreER^T2^ into the same region (**Figure C**). Each Cre line was crossed with *Rosa26*-Ai14 reporter mice for lineage-tracing analyses.

Four-week-old male and female mice received tamoxifen (75 mg/kg/day, intraperitoneal injection) for 5 consecutive days and were euthanized for tissue collection 5 days after the final injection (**Figure C**). The distribution of *Dcn-*lineage cells was evaluated across 4 distinct aortic regions: the ascending aorta, descending thoracic aorta, suprarenal abdominal aorta, and infrarenal abdominal aorta. In all 4 regions, *Dcn-*lineage cells were predominantly localized to the adventitia (**Figure D**), with only a few cells detected in the endothelial layer along the inner curvature of the ascending aorta. This distribution pattern was consistent between the P2A- and IRES-based *Dcn-*CreER^T2^ mouse lines.

Because DCN is a secreted protein, its immunostaining does not necessarily identify the cells that produce it and may therefore be unreliable for identifying individual fibroblasts. To further characterize the cellular identity of *Dcn-*lineage cells, we performed immunostaining for PDGFRα, a widely used marker for fibroblast identification, and MYH11, a marker of SMCs, in aortic sections from both *Dcn-*CreER^T2^ mouse lines. The *Dcn*-lineage reporter identified a broader cell population in the aortic adventitia than PDGFRα immunostaining, with many *Dcn*-lineage cells also positive for PDGFRα, suggesting that decorin provides more comprehensive coverage of the fibroblast population (**Figure E**). In contrast, no colocalization of the *Dcn-*lineage reporter signal with MYH11 was detected (**Figure F**).

Our findings demonstrate that both *Dcn-*CreER^T2^ mouse lines predominantly label adventitial cells throughout the aorta, many of which express PDGFRα, with no detectable colocalization with MYH11. These results support the use of both mouse lines for lineage tracing of aortic adventitial fibroblasts. Beyond lineage tracing, these *Dcn-*CreER^T2^ mouse lines enable the investigation of fibroblast function through conditional gene deletion. Collectively, these mouse lines provide valuable genetic tools for elucidating the fate and functions of aortic adventitial fibroblasts and their contributions to aortic diseases.

## Figure Legend

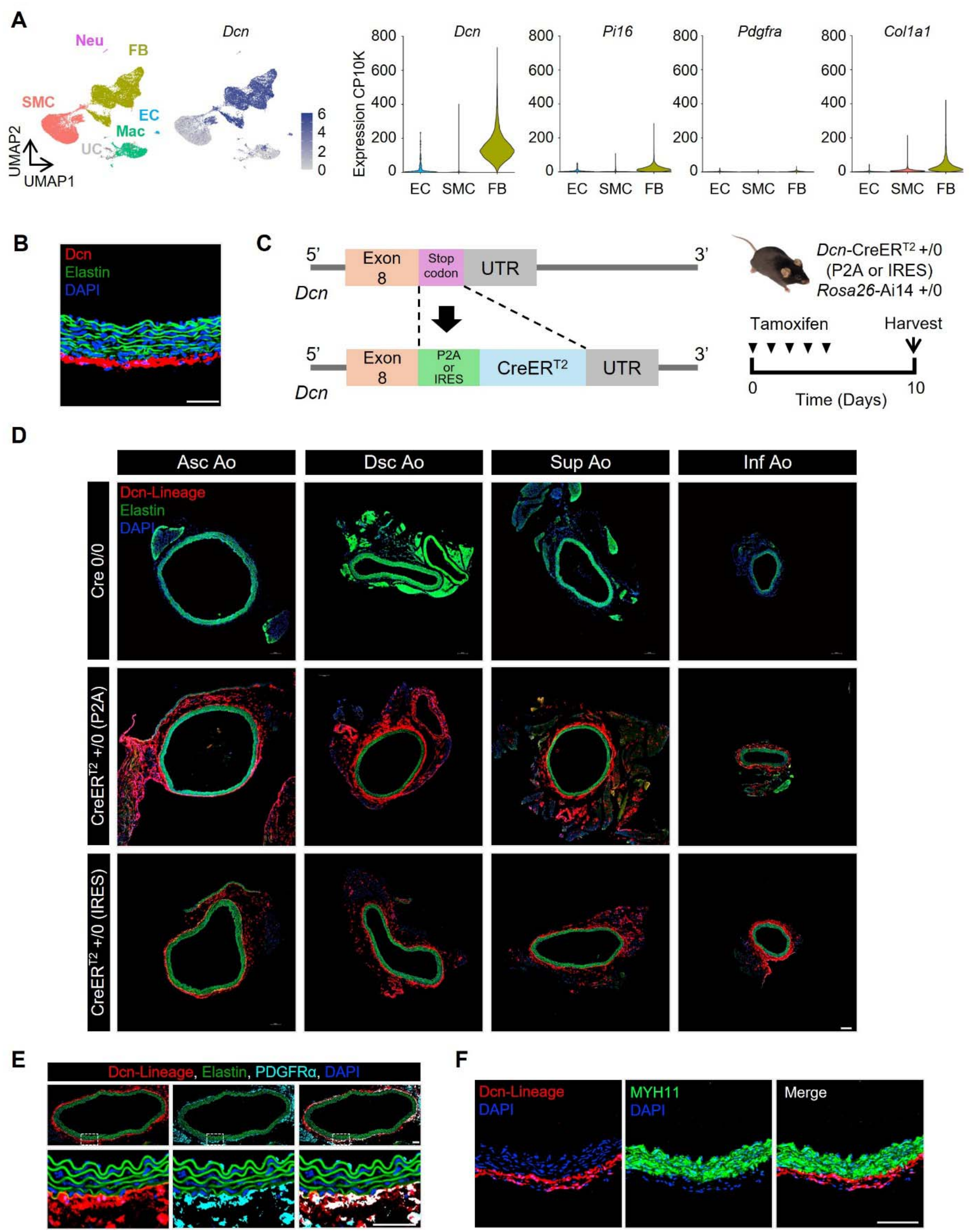
*Dcn*-lineage tracing labeled adventitial fibroblasts throughout the mouse aorta. **A**, UMAP of aortic cell populations, feature plot showing *Dcn* mRNA abundance, and violin plots for major fibroblast markers in single-cell RNA sequencing using normal ascending aortas. SMC indicates smooth muscle cell; FB, fibroblast; EC, endothelial cell; Mac, macrophage; Neu, neural cell; UC, unclassified. **B**, Representative confocal image of DCN immunostaining in a mouse aortic section. **C.** Schematic of the genetic design of the two *Dcn-*CreER^T2^ mouse lines and experimental design of lineage tracing using *Dcn-*CreER^T2^ mice. **D**, Representative confocal images showing the distribution of *Dcn-*lineage cells in the ascending aorta (Asc Ao), descending thoracic aorta (Dsc Ao), suprarenal abdominal aorta (Sup Ao), and infrarenal abdominal aorta (Inf Ao). Representative images of immunostaining for **E**, PDGFRα and **F**, MYH11 in aortic sections with *Dcn-*lineage reporter signal. Arrowheads indicate CD31-positive *Dcn-*lineage cells. Scale bar = 50 (B, E), or 100 µm (D, F).

