## Supplementary material for "Novel Decorin-CreER^T2^ Mouse Lines for Lineage Tracing of Aortic Adventitial Fibroblasts": Suppl Materials

**MAJOR RESOURCES TABLES**

**Table I. Mouse Models Used in This Study**

| **Strain** | **Background Strain** | **Sex** | **Other Information** |
| --- | --- | --- | --- |
| Ai14: B6.Cg-*Gt(ROSA)26 Sor^tm14(CAG-tdTomato)Hze^*/J | C57BL/6J | Female | #007914, The Jackson Laboratory |
| *Dcn*(P2A)-CreER^T2^ +/0 | C57BL/6J | Male | Developed by the authors |
| *Dcn*(IRES)-CreER^T2^ +/0 | C57BL/6J | Male | Developed by the authors |
| *Dcn-*CreER^T2^ 0/0 or +/0; Ai14 +/- | C57BL/6J | Male and Female | Breeding Scheme:  Male: *Dcn(P2A or IRES)-CreERT2 +/0*  Female: Ai14 +/+  Offspring:  *Dcn-*CreERT2 0*/0;*Ai14 +/- *and Dcn-*Cre ER^T2^ +/0*;*Ai14 *+/-* littermates |
| *Dcn-*CreER^T2^ 0/0 or +/0*;* Ai14 +/- |  |  |  |

**Table II. Primary Antibodies for Immunostaining**

| **Antibody** | **Vendor** | **Cat #** | **Working Concentration** |
| --- | --- | --- | --- |
| Decorin | abcam | ab277636 | 0.5 µg/mL |
| PDGFRα | R&D | AF1062 | 10.0 µg/mL |
| MYH11 | abcam | ab125884 | 0.9 µg/mL |

**Table III. Secondary Antibodies for Immunostaining**

| **Antibody** | **Vendor** | **Cat #** | **Working Concentration** |
| --- | --- | --- | --- |
| Horse anti goat DyLight 488 | Vector | DI-3088 | 1.5 µg/mL |
| Donkey anti rabbit Alexa 647 | abcam | ab150067 | 2.0 µg/mL |

**ARRIVE Essential 10 Checklist**

| **Item** | **Application** |
| --- | --- |
| Ethics | Approved by the University of Kentucky IACUC (Protocol #: 2018-2967) |
| Sex | Both male and female mice |
| Inclusion criteria | Based on genotype, sex, age, and overall health appearance |
| Exclusion criteria | Based on inconsistent genotypes between pre-study and post-study verification, and medical cases reported by a veterinarian |
| Sample size | 3-5 for lineage tracing and immunostaining |
| Sample size calculation | None |
| Primary endpoint | *Dcn*-lineage cell distribution |
| Randomization | Study mice were numbered and grouped randomly based on their genotype and sex |
| Blinding | None |
| Statistical analysis | N/A |
| Statistical method | N/A |
| Data availability | Raw data supporting the findings of this study are available from the corresponding authors upon reasonable request. |
